# Limited constancy of liquid composition judgments across lighting directions

**DOI:** 10.64898/2026.12.10.773042

**Authors:** Takuma Morimoto, Peter Fairhurst, Joshua S. Harvey, Lexi Reynard, Li Shiwen, Allie C. Schneider, Hannah E. Smithson

## Abstract

Translucent materials such as wax, skin and milky liquids owe their appearance to subsurface scattering of light. Images of such materials carry information about their composition, but that information is confounded with the lighting of the scene. Can observers judge the composition of a translucent liquid stably across different lighting conditions? Observers judged which of two glasses contained the milkier liquid, in high dynamic range photographs of milk in water (Experiment 1) and milk in dilute coffee (Experiment 2), with five milk concentrations crossed with five lighting directions from backlit to frontlit. Perceptual scales derived by maximum likelihood conjoint measurement showed that constancy was limited: backlit mixtures looked milkier than frontlit ones, most of all at low milk concentrations, and the pattern was highly similar for the two liquids. Among 308 image statistics computed from each image, the judgments were well predicted by simple statistics that are affected by lighting direction, for example the mean lightness of the body of the liquid, which rises with milk but also with backlighting. Statistics that followed milk concentration regardless of lighting, mostly lightness statistics of the liquid surface, were present in the images but predicted the human judgments poorly, whereas a cue integration model combining a small number of image statistics predicted judgments across both liquids. Judgments of liquid composition thus show limited but systematic constancy across variations in lighting direction.

## 1. Introduction

Many everyday materials are translucent: light entering wax, marble, skin or a glass of milky coffee is scattered beneath the surface before it re-emerges, and this subsurface light transport gives such materials their characteristic appearance (Koenderink & van Doorn, 2001; Jensen et al., 2001; Fleming & Bülthoff, 2005; Gigilashvili et al., 2021b). Because the transport depends on how strongly the medium scatters and absorbs, the image also carries information about composition: in milk diluted with water, scattering follows the concentration of fat and protein particles (Narasimhan et al., 2006; Frisvad et al., 2007). To what extent the visual system extracts information about physical properties from images is a central question in material perception (Adelson, 2001; Anderson, 2011; Fleming, 2014, 2017; Nishida, 2019). But the image is not determined by material composition alone. A glass of dilute milk lit from behind appears to glow, as forward-scattered light fills the liquid; lit from the front, the same glass looks dark and flat. Backlighting is among the strongest determinants of translucent appearance (Fleming & Bülthoff, 2005; Gkioulekas et al., 2013; Xiao et al., 2014; Gigilashvili et al., 2021b), and the importance of illumination geometry has been confirmed repeatedly (Motoyoshi, 2010; Nagai et al., 2013; Sawayama et al., 2022).

This is a constancy problem: either the visual system discounts the lighting and recovers a stable estimate of the material, or its judgments inherit the variance that lighting introduces. Perceived gloss, roughness and lightness show partial constancy across illumination (Fleming et al., 2003; Ho et al., 2006; Pont & te Pas, 2006; Olkkonen & Brainard, 2010; Motoyoshi & Matoba, 2012; Chadwick & Kentridge, 2015; Zhang et al., 2019; Morimoto et al., 2023; Morimoto, Akbarinia, et al., 2026), as does perceived translucency (Xiao et al., 2014; Sawayama et al., 2022). Building on classical transparency research, in which a thin filter attenuates the background (Metelli, 1974; Singh & Anderson, 2002b; Faul & Ekroll, 2011; for thick transparent materials, see Fleming et al., 2011), many image cues for translucency have been proposed: a scattering volume lowers luminance contrast, blurs what is seen through it, makes the intensity and the saturation of the transmitted light covary, and produces a soft glow (Singh & Anderson, 2002a; Fleming et al., 2004; Fleming & Bülthoff, 2005; Mivehforoushi et al., 2023). It also alters the non-specular image components (Motoyoshi, 2010), the intensity profile across edges (Gkioulekas et al., 2015) and the relation between shading and shape (Marlow et al., 2017; Marlow & Anderson, 2021). These cues interact with gloss, relief and caustics (Gigilashvili et al., 2021a, 2022a; Kiyokawa et al., 2023; Arfaie Oghani et al., 2025), are exploited in paintings (Di Cicco et al., 2020; Wijntjes et al., 2020) and emerge in representations learned from images (Storrs et al., 2021; Liao et al., 2023). All of them depend on the lighting geometry (Chowdhury et al., 2017; Xiao et al., 2020; Gigilashvili et al., 2022b), and most of them are luminance cues; color has received less attention (Chadwick et al., 2019; Liao et al., 2022; Hassan & Gigilashvili, 2023). Most studies, moreover, have used rendered stimuli and asked observers to rate “translucency” itself, an attribute that observers might define in different ways (Urban et al., 2019; Gigilashvili et al., 2021b; Yadegari & Gorji Kandi, 2025).

Here we ask whether judgments of the composition of a translucent liquid survive a change of lighting direction. Following Chadwick et al. (2018), who had observers judge the milk and tea content of photographs of real tea under fixed lighting, we asked how much milk a glass of liquid contains: a question that anyone can answer intuitively, that has a physical ground truth, and that measures a judgment about the material without first defining translucency. The distinction has a precedent in color constancy, where observers can be asked to match surfaces as if they were “cut from the same piece of paper”, a judgment about the material, or to match their hue and saturation, a judgment about appearance (Arend & Reeves, 1986); our task is of the first kind. The stimuli were high dynamic range (HDR) photographs of real liquids, milk in water (Experiment 1) and milk in dilute coffee (Experiment 2). An HDR display allows faithful reproduction of the high intensity and high contrast within images of backlit liquids, which is not possible on a standard display. Our question thus concerns judgments made from images: how observers judge the composition of a liquid from a static photograph. This is not the same as judging a liquid in the world, where motion, binocular vision and the freedom to move add information, but image-based judgments are a tractable way to find the visual information that perceptual judgments of liquid composition follow. Five milk concentrations were crossed with five lighting directions, from backlit to frontlit, and the judgments were analyzed with maximum likelihood conjoint measurement (MLCM; Ho et al., 2008; Knoblauch & Maloney, 2012), which yields a perceptual scale over both dimensions. To investigate what observers may base their judgments on, we computed a set of image statistics from each stimulus and asked two questions: (i) whether any statistic follows the milk concentration regardless of lighting direction, that is, whether the images contain a signal that would support constancy, and (ii) which statistics follow the judgments. Finally, we asked how well a single linear model, which weights a few statistics in the same way for both liquids, predicts the judgments.

## 2. General methods

### 2.1 Stimuli

Stimuli were HDR photographs of a cylindrical glass tumbler on a white surface marked with a black grid, in a light-controlled room (Figure 1). Each glass contained a total of 40 ml of liquid, including a small volume of milk (0.03–0.44 ml), yielding one of five milk concentrations, M1 (most dilute) to M5 (most concentrated). The light source, a projector fitted with a diffuser, was moved to five positions, A1 (most backlit) to A5 (most frontlit), around the glass at a constant distance of 55 cm; we specify a lighting direction by the angle θ at the glass between the direction to the camera and the direction to the light. The 5 × 5 design (milk concentration × lighting direction) gave 25 stimuli per experiment (see Figure 2 for reproductions of the stimulus images, plus the associated milk volumes and angles; those of Experiment 2 differed slightly). Scene, glass, background and camera were fixed, so the images within a set differ only in the liquid and the lighting. The five levels of each dimension were set to be perceptually equally spaced, from a pilot experiment with maximum likelihood difference scaling (Maloney & Yang, 2003; Knoblauch & Maloney, 2008) over nine concentrations and nine lighting directions.

**Figure 1.**
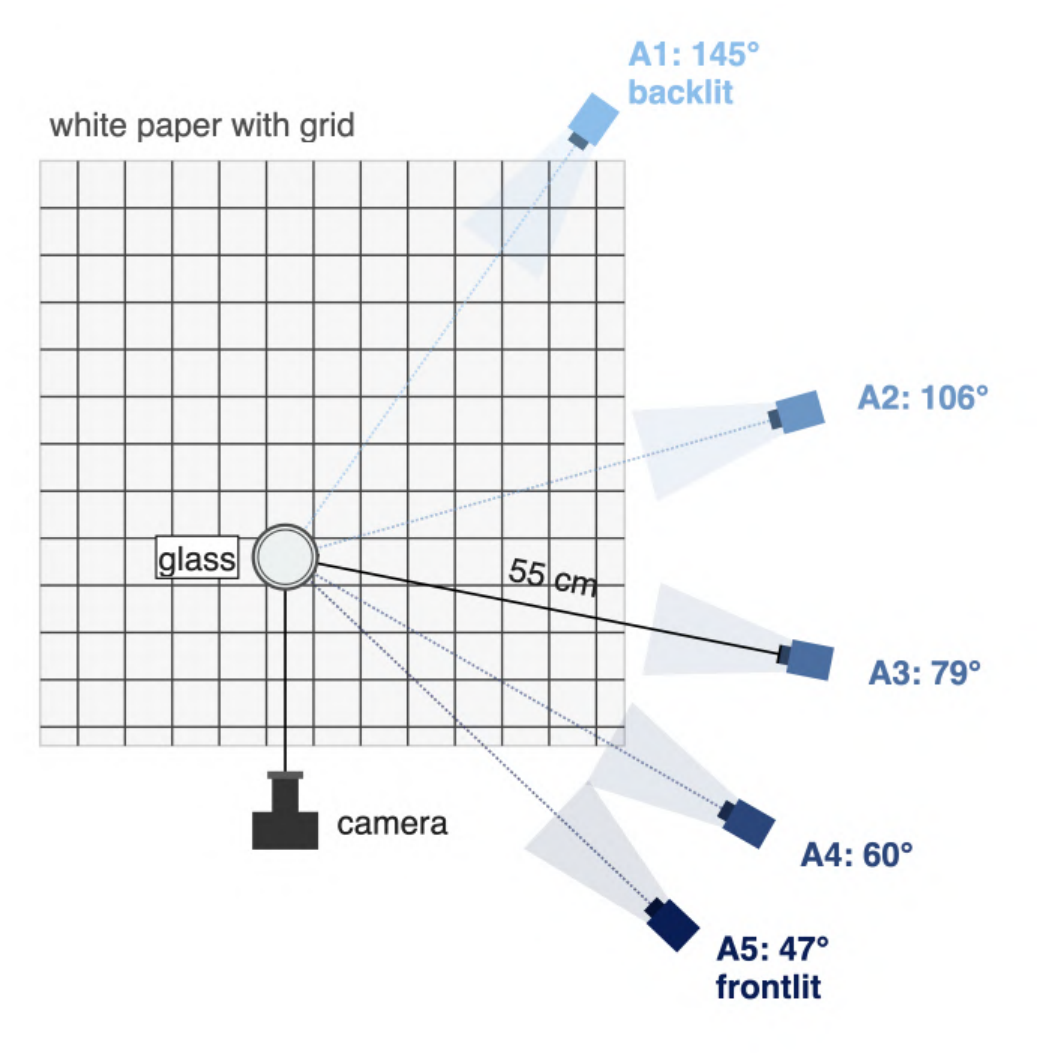
Geometry of the photographs, seen from above. The light source was moved around the glass to the five lighting directions A1 to A5, always 55 cm from the glass; θ is the angle at the glass between the direction to the camera and the direction to the light (180° would be directly behind the glass). The angles are those of Experiment 1; those of Experiment 2 differ by less than 2°. Colors denote the lighting directions as in the following figures.

**Figure 2.**
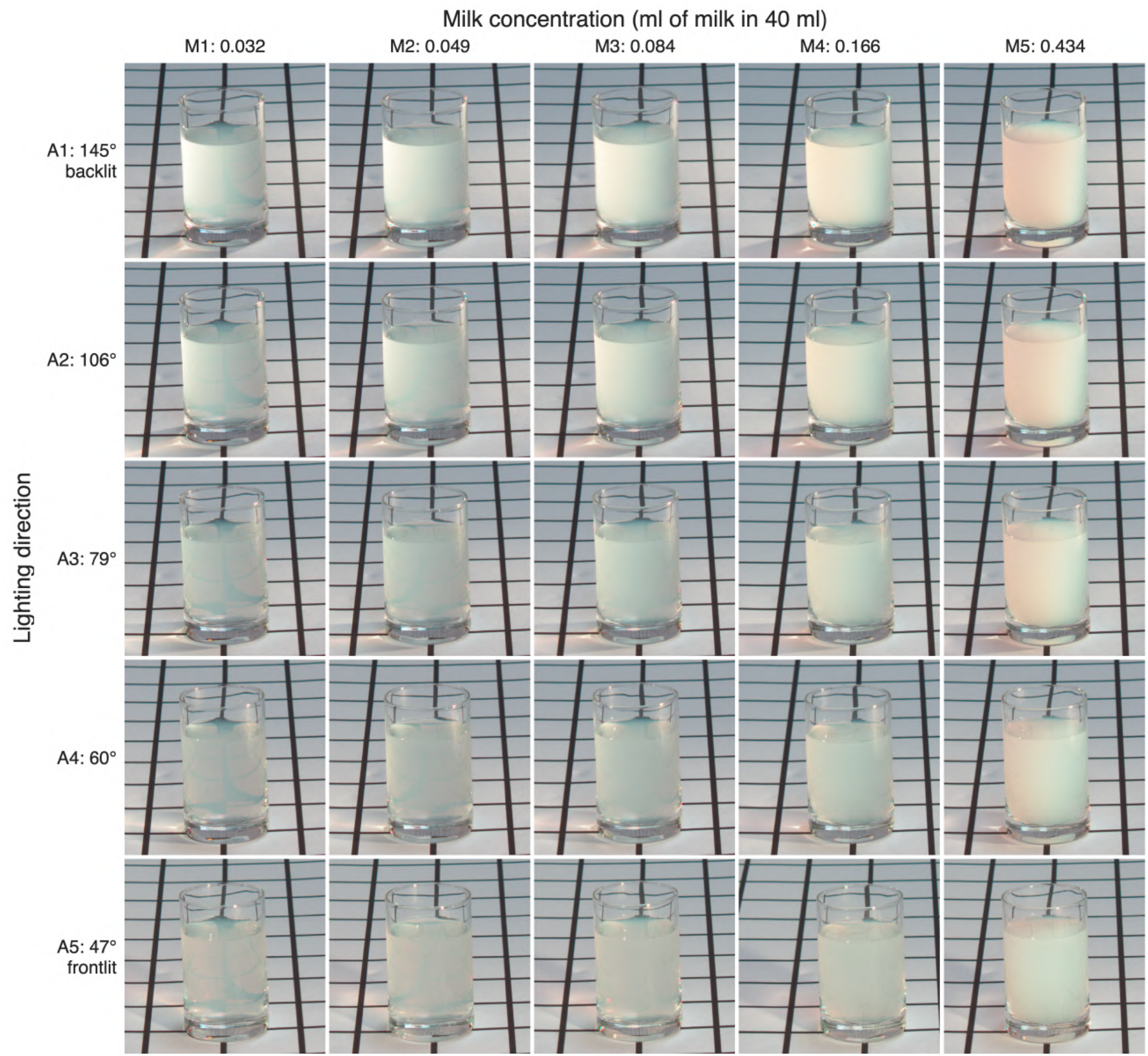
Reproductions of the 25 stimuli of Experiment 1 (milk in water). Milk concentration increases from left to right (M1 to M5: 0.032, 0.049, 0.084, 0.166 and 0.434 ml of milk in a total volume of 40 ml) and lighting direction changes from backlit at the top (A1) to frontlit at the bottom (A5: θ = 144.8°, 105.7°, 78.9°, 60.1° and 46.5°). Images are tone-mapped for reproduction; the experiment used the high dynamic range images.

Photographs were taken with a calibrated Canon EOS 1200D in manual mode (raw format, so that no automatic exposure or color correction was applied; Troscianko & Stevens, 2015), at ten exposures per stimulus that were combined into one HDR radiance image (Debevec & Malik, 1997). Camera RGB was converted to CIE XYZ with a 3 × 3 matrix fitted to a MacBeth ColorChecker chart, photographed under the D65 illumination of a light booth (Judge QC, X-Rite, Grand Rapids, MI) and measured with a spectroradiometer (PR-670, Photo Research), after linearizing each channel; the 23 patches within the camera’s gamut were reproduced with a mean CIEDE2000 difference (Sharma et al., 2005) of 1.4. For display, the images were cropped to a fixed region around the glass.

### 2.2 Apparatus

Stimuli were shown on the HDR display described by Hexley et al. (2020), in which a digital light projector provides a spatially modulated backlight to an LCD panel, giving a peak luminance of 3,200 cd/m². Images were scaled so that a constant reference light in the scene was reproduced at the peak luminance; the white paper of the scene then had a luminance of about 580 cd/m², the stimulus images a mean luminance of about 490 cd/m² in Experiment 1 and 450 cd/m² in Experiment 2, and the brightest parts of the backlit liquids reached about 3,100 and 2,100 cd/m². Observers viewed the display binocularly from a distance of 40 cm in a dark room. The LCD panel measured 20 × 15 cm (2048 × 1536 pixels), and the two stimuli of a trial appeared side by side at its center on a black background. Each image subtended about 13° × 12° of visual angle, and the two were separated by a gap of 1.4°. The experiment ran in MATLAB with the Psychophysics Toolbox (Brainard, 1997; Pelli, 1997).

### 2.3 Observers

Twenty observers with normal or corrected-to-normal acuity and normal color vision took part (thirteen in Experiment 1, seventeen in Experiment 2, ten in both); one who did not complete all sessions was excluded (leaving twelve in Experiment 1, sixteen in Experiment 2, nine in both). The study was approved by the Central University Research Ethics Committee at the University of Oxford (RE77333/RE009); observers gave written informed consent and were financially compensated for their time.

### 2.4 Maximum likelihood conjoint measurement

On each trial the observer pressed the left or right arrow key to indicate which of the two stimuli “looked most milky”. Observers were never asked about lighting and were not told that it varied. A session comprised all 300 pairs of the 25 stimuli in random order; each observer completed four sessions per experiment, giving 1,200 trials in total, so that every pair was judged four times. MLCM (Ho et al., 2008; Knoblauch & Maloney, 2012) recovers from the paired comparisons a perceptual scale value for each of the 25 stimuli, assuming that the observer compares the two stimuli on a single decision variable with additive Gaussian noise. We fitted two nested models: the additive model, in which each scale value is a contribution of concentration plus a contribution of lighting, so that lighting shifts the whole scale by a constant amount, and the saturated model, which estimates the 25 values freely and so lets the effect of lighting depend on concentration. Models were fitted by maximum likelihood to each observer’s responses over all trials, with bootstrap standard deviations. Each observer’s scale was normalized so that 0 is the stimulus that looked least milky and 1 the stimulus that looked milkiest to that observer; group means are averages of these normalized scales.

### 2.5 Image statistics

We computed 308 image statistics from the XYZ image of each stimulus (Figure 3), in three regions of interest, because observers rely on particular parts of an object when judging lightness and translucency (Nagai et al., 2013; Toscani et al., 2013): the whole glass, the surface of the liquid, visible as an ellipse below the rim, and the body of the liquid seen through the side of the glass. Color was expressed in CIELAB relative to the white paper of the same image. The white reference was computed separately for each image, as the median color of the paper visible around the glass (the brighter half of the pixels outside the glass, which leaves out the grid lines and shadows), so that it does not depend on any one location on the paper and L* = 100 is the paper as it was lit in that image. Three families of statistics were computed in each region, drawn from measures that have been related to material and color perception (Motoyoshi et al., 2007; Sharan et al., 2008; Motoyoshi, 2010; Wiebel et al., 2015; Sawayama et al., 2017; Milojevic et al., 2018; Ponting et al., 2023). Table A1 in the Appendix defines each statistic. These are grouped into (i) color statistics, which summarize the distributions of lightness, a*, b*, chroma and saturation over the pixels of the region; (ii) spatial-frequency statistics, which describe the contrast and the Fourier amplitude spectrum of the luminance image and of the saturation image (Portilla & Simoncelli, 2000); and (iii) structure statistics, which describe gradients and edges across the region and, for the body of the liquid, how color varies down and across it. Figure A1 in the Appendix illustrates how each type of statistic is computed. Of the 308, 179 depend on color (a*, b*, chroma, saturation or hue) and 129 on luminance only. Each statistic is a 5 × 5 matrix over the same grid as the perceptual scales. We relate a statistic to each observer’s normalized scale by *R*², the proportion of the variance of the scale that it explains across the 25 stimuli, and report the mean across observers. Fits to the group-mean scale rank the statistics very similarly and give values about 0.1 higher; they are noted where relevant.

**Figure 3.**
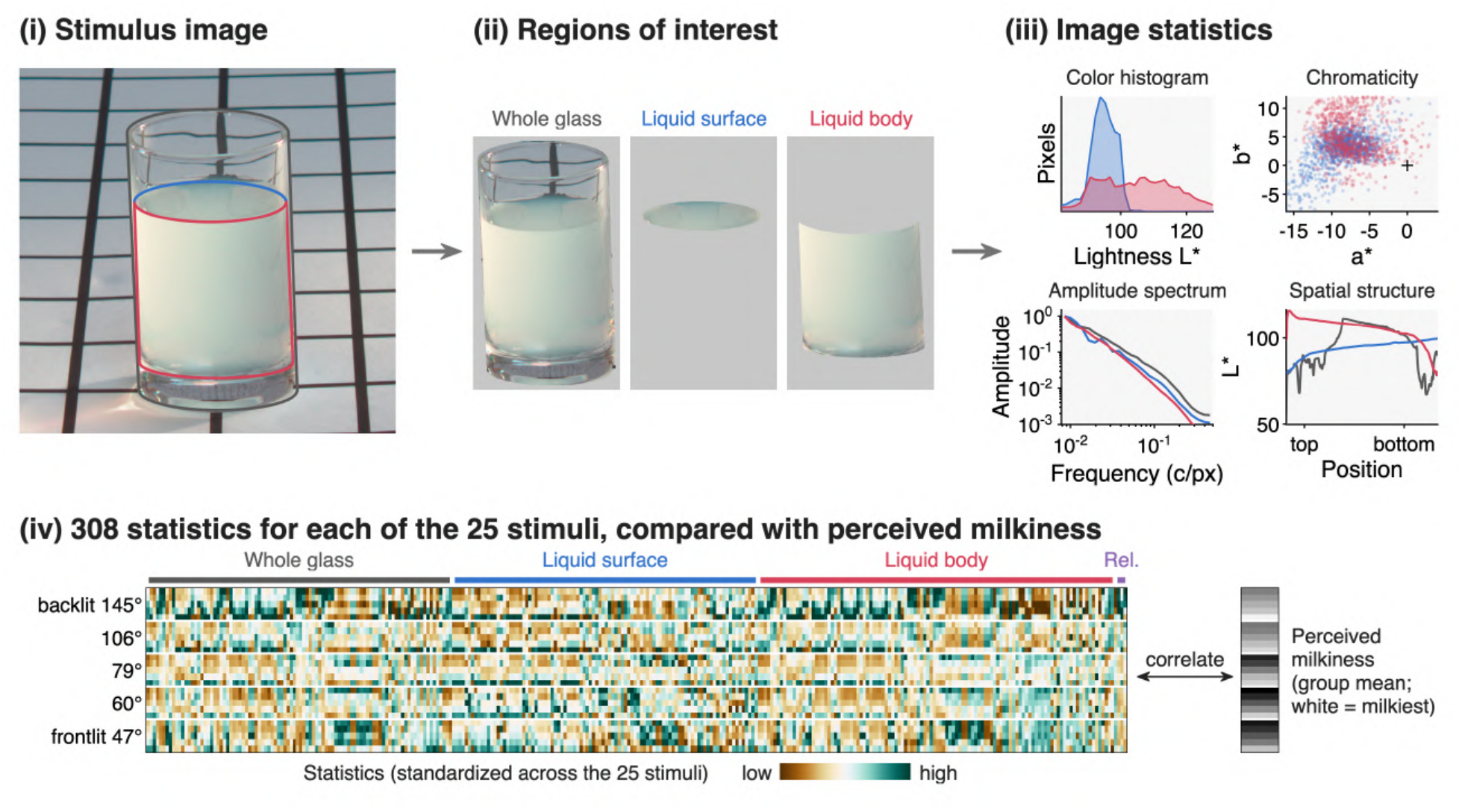
From stimulus image to image statistics. (i) Each stimulus image (here M3A2 of Experiment 1) was analyzed within three regions of interest (ii): the whole glass (gray), the surface of the liquid (blue) and the body of the liquid (red). (iii) Examples of what the families of statistics measure: the histogram of a color coordinate (here lightness) over the pixels of a region, the chromaticities of the pixels (the cross marks the white paper), the amplitude spectrum of the luminance image, and the change of lightness from the top to the bottom of the region (the mean L* of each row of pixels of the region; one curve per region, in the colors of (ii)). (iv) The 308 statistics (columns, grouped by region; ‘Rel.’ denotes statistics that compare regions) for the 25 stimuli (rows, grouped by lighting direction; within each group, milk concentration increases from top to bottom). The color of each cell is the value of the statistic, standardized across the 25 stimuli (brown, low; green, high). The gray column on the right is the group-mean perceived milkiness of the same 25 stimuli (white, milkiest); each statistic is correlated with it across the stimuli.

## 3. Experiment 1: milk in water

### 3.1 Group-mean perceptual scale

Figure 4 shows the group-mean perceptual scale against milk concentration, with one curve per lighting direction (a), and with one curve per concentration (b). Perfect constancy would make the five curves in (a) coincide and those in (b) horizontal. There were clear, systematic deviations from perfect constancy. Milkiness rose with concentration at every lighting direction, but at the same concentration a backlit glass looked much milkier than a frontlit one. The difference between the backlit (A1) and the frontlit (A5) curve, averaged over the five concentrations, can be used to summarize the lighting effect. It was 0.33, a third of the response range (95% CI 0.24 to 0.42; *t*(11) = 8.11, *p* < 0.001; here, and below, observers are the unit of every statistical test, two-tailed, α = 0.05, and error bars are standard errors across observers; concentration, lighting and their interaction were all significant in a repeated-measures analysis of variance, *F*(4, 44) = 160.0, *F*(4, 44) = 67.9 and *F*(16, 176) = 7.96, all *p* < 0.001). In physical terms, the most dilute mixture lit from behind (M1A1) looked milkier than a mixture with more than twice as much milk lit from the front (M3A5; paired *t*(11) = 2.85, *p* = 0.016) and did not differ reliably from one with five times as much (M4A5; mean difference 0.02 of the response range, 95% CI −0.06 to 0.10; *t*(11) = 0.51, *p* = 0.62).

**Figure 4.**
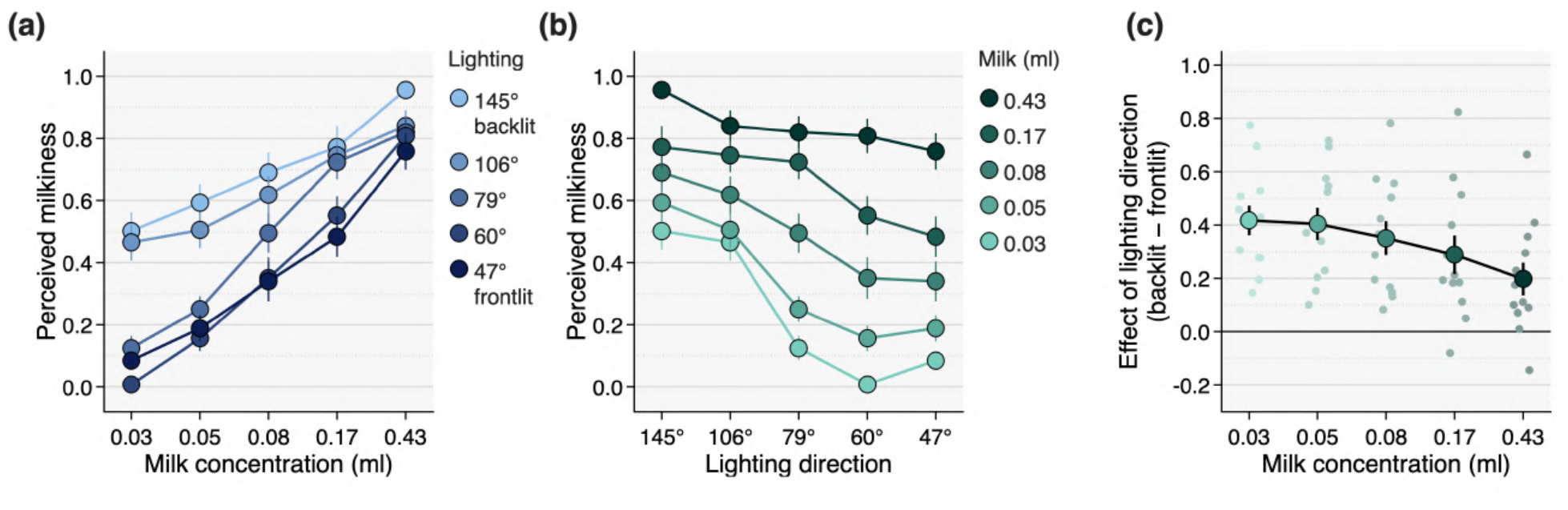
Group-mean perceptual scale of Experiment 1 (milk in water, *n* = 12). (a) Perceived milkiness against milk concentration, one curve per lighting direction. (b) The same values against lighting direction, one curve per milk concentration. (c) Lighting effect, the difference in perceived milkiness between the backlit (A1) and the frontlit (A5) stimulus, at each milk concentration; small symbols are individual observers, large symbols show their mean. Each observer’s scale was normalized to [0, 1] before averaging; error bars are standard errors across observers.

The lighting effect was largest for the most dilute mixture (0.42) and smallest for the most concentrated (0.20; Figure 4c; paired *t*(11) = 2.21, *p* = 0.049): constancy is poorest for dilute mixtures. A plausible explanation for this pattern derives from the physics of light–liquid interactions. A dilute mixture contains few scattering particles and is optically thin: most of the light that leaves it has been scattered at most once, so the liquid transmits or reflects the light depending on where it comes from. A concentrated mixture contains many scattering particles and is optically thick: it is dominated by multiple scattering events and its radiance depends less on the direction of the light.

### 3.2 Individual observers

Figure 5 shows the perceptual scale of each of the 12 observers. The observers agreed well with one another: the scale of each observer was predicted by the mean of the other eleven with *R*² = 0.85. But the lighting effect varied from 0.08 (S8, whose five curves nearly coincide) to 0.52 (S19, whose backlit curve lies above the others at nearly every concentration).

**Figure 5.**
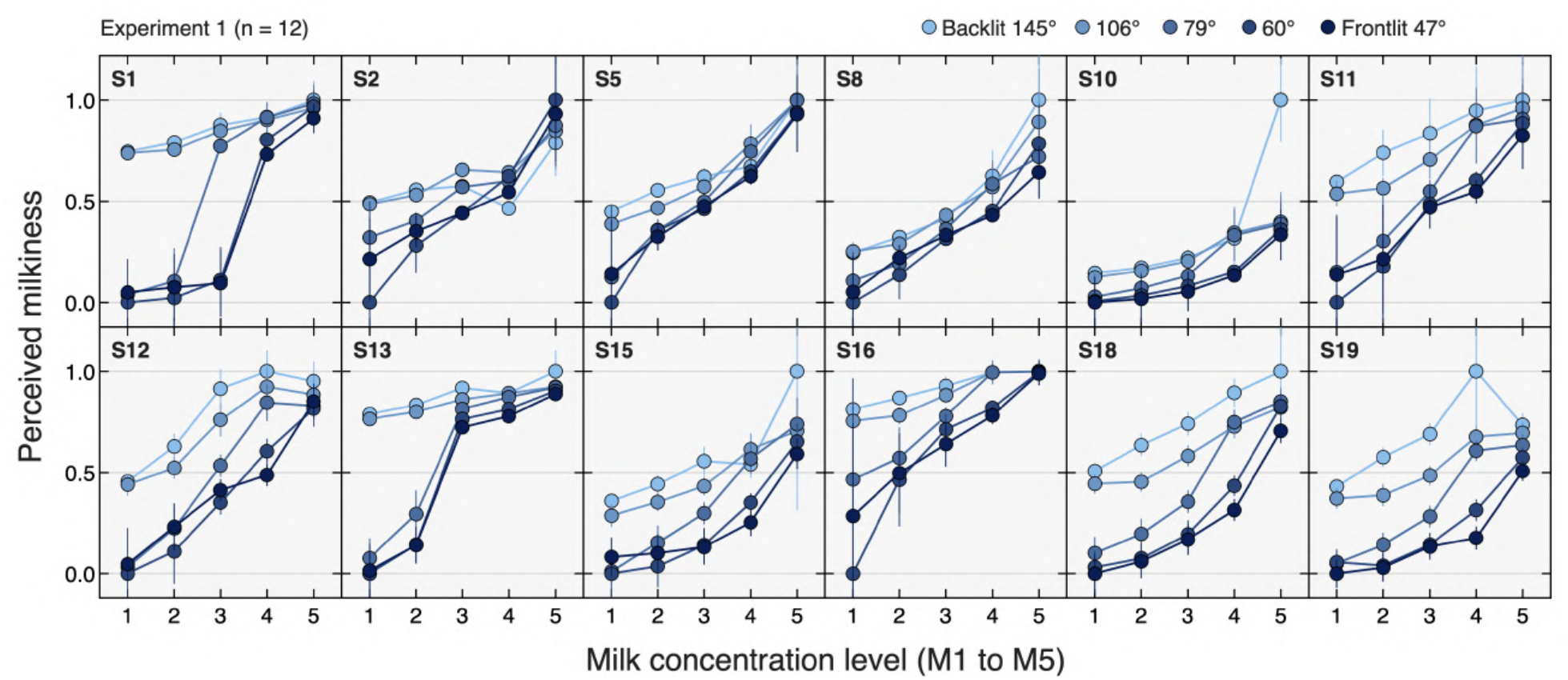
Perceptual scales of the 12 observers of Experiment 1, plotted as in Figure 4a, one panel per observer. Observer labels are the same in Figure 10. Error bars are bootstrap standard deviations, from the MLCM analysis.

### 3.3 The additive model

The additive model, in which lighting shifts the whole curve by a constant amount, summarizes constancy in one number: across observers, lighting direction had on average half the effect of milk concentration (0.34 against 0.66 of the response range; paired *t*(11) = 5.18, *p* < 0.001; Figure 6). Because the lighting effect in fact shrinks with concentration, the additive model fitted every observer worse than the saturated model (likelihood-ratio tests on each observer’s 1,200 trials, all *p* < 0.001), and the analyses that follow use the saturated scales.

**Figure 6.**
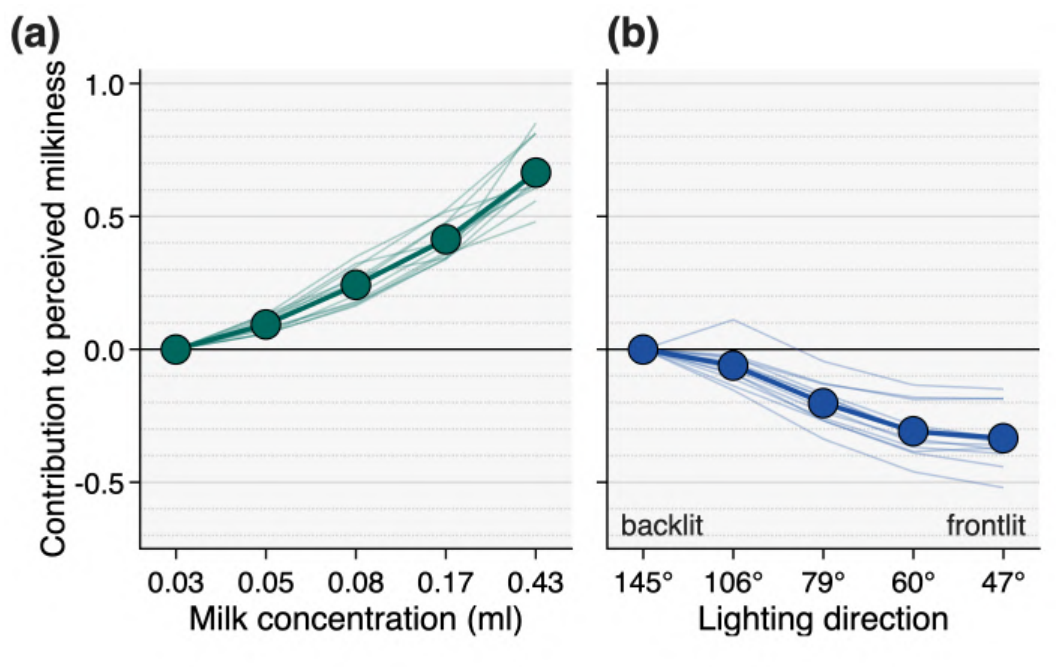
Additive conjoint model, Experiment 1. (a) Contribution of milk concentration to perceived milkiness, relative to the most dilute mixture. (b) Contribution of lighting direction, relative to the backlit condition. The additive model was fitted to each observer’s responses (thin lines). Filled circles are the means across observers, with standard errors.

### 3.4 Image statistics: what do the judgments follow?

Figure 7a shows, for every statistic, the proportion of the variance of the observers’ scales that it explains (*R*², averaged over observers), and Figure 7b names the fifteen best. Two reference levels are drawn. The first is a chance level. With 308 statistics and 25 stimuli, some statistic may correlate with the scales by chance alone. We therefore shuffled the 25 stimuli of the observers’ scales 1,000 times, recorded each time the highest *R*² reached by any of the 308 statistics, and took the 95th percentile of these maxima (0.35; 136 statistics exceeded it). The second is the agreement between observers (0.85, the *R*² between one observer’s scale and the mean of the others). The best statistics (*R*² = 0.82, named in Figure 7a) were the lower quartile of saturation over the whole glass and the fraction of the body of the liquid brighter than the paper, followed by other color and structure statistics of the glass and the body.

**Figure 7.**
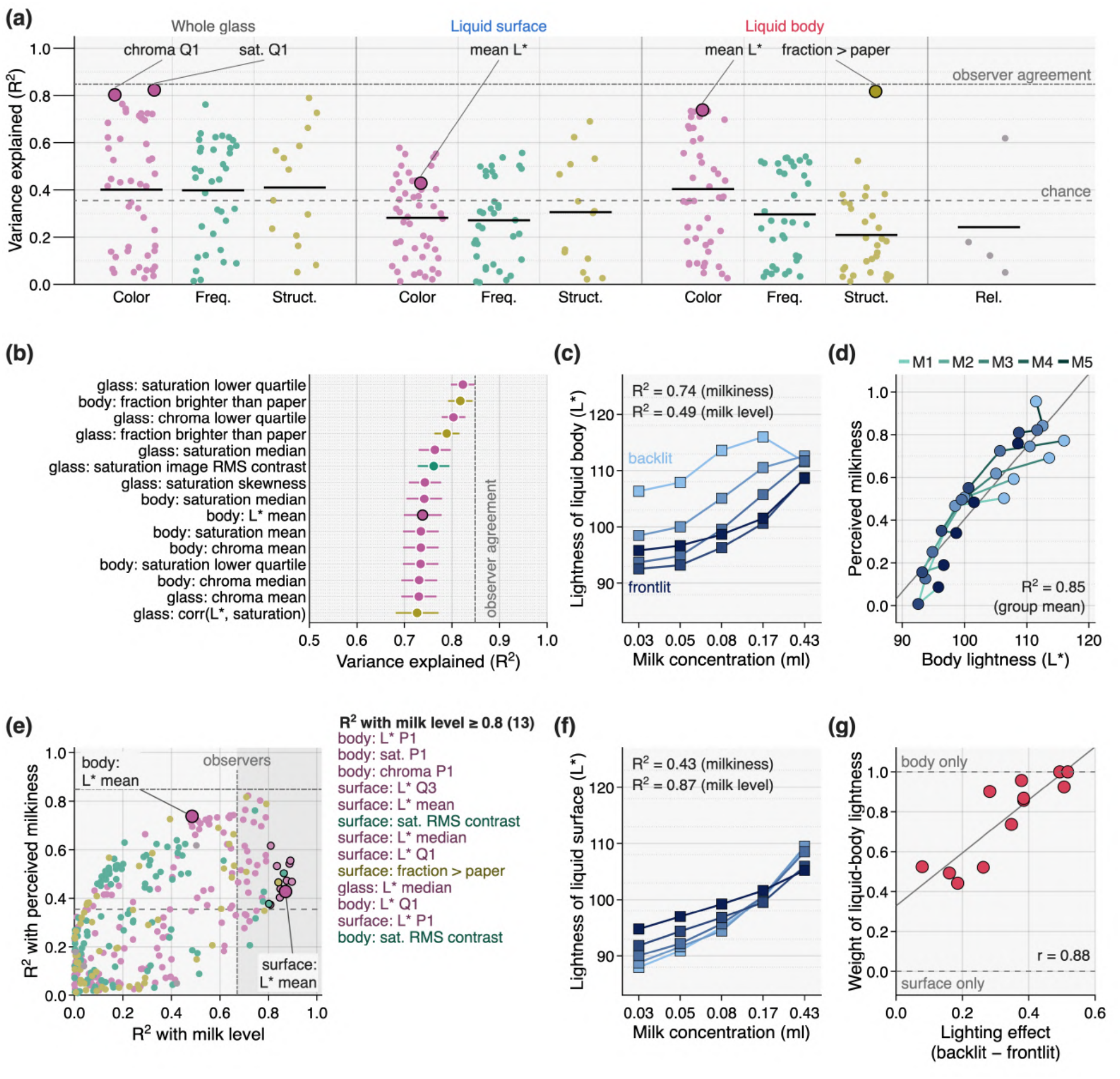
Image statistics and perceived milkiness, Experiment 1. (a) Proportion of variance in the observers’ perceptual scales explained by each of the 308 image statistics (*R*² was computed for each observer’s scale and then averaged over observers), grouped by region of interest and colored by family (Color; Freq., spatial frequency; Struct., structure; Rel., statistics that compare regions). Short black lines mark the mean of each group, the dashed line shows the chance level and the dash-dotted line shows the agreement between observers. The three best statistics, named above the dots, are shown as outlined symbols, along with the two lightness signals (mean L*). (b) The fifteen best statistics, with standard errors across observers. (c) Mean lightness of the liquid body against milk concentration, one curve per lighting direction (colors from light to dark blue denote the lighting direction, from backlit, A1, to frontlit, A5); L* = 100 is the white paper. (d) Group-mean perceived milkiness against the mean lightness of the liquid body; symbol colors denote the lighting direction as in (c), and lines join the stimuli of the same milk concentration (light to dark green, M1 to M5). (e) Constancy signals: for each statistic, its *R*² with perceived milkiness, as in (a), against its *R*² with milk level, the scale of an observer with perfect constancy, colored by family; the vertical dash-dotted line is the *R*² of the observers’ group-mean scale with milk level, so that the statistics in the shaded region, to its right, followed milk level more closely than the observers did; the horizontal lines are as in (a). The statistics with *R*² ≥ 0.8 with milk level are outlined and listed beside the panel (sat., saturation; P1, 1st percentile; Q1 and Q3, quartiles; fraction > paper, fraction of pixels brighter than the paper), and the two lightness signals are named. (f) Mean lightness of the liquid surface, plotted as (c), with the same line colors. (g) Relative weight of the body lightness in a fit of the two lightness signals to each observer’s scale (1, body only; 0, surface only), against the observer’s lighting effect; one point per observer.

Many of the best statistics are closely related and share one property: they rise with backlighting as well as with milk. We use the simplest of them, the mean lightness of the body of the liquid, as an example. We do not claim that observers exclusively rely on it; the point is that a statistic this simple, if it is affected by lighting, captures the judgments. Figure 7c shows how it depends on the stimulus: the body gets lighter as milk is added, but also as the light moves behind the glass, where the liquid glows brighter than the paper, and the effect of lighting is largest for the most dilute mixture, mirroring the perceptual interaction. Figure 7d shows how closely perceived milkiness follows it (*R*² = 0.74 averaged over observers, 0.85 for the group-mean scale). The two statistics that fitted best overall, the lower quartile of saturation over the glass and the fraction of the body brighter than the paper, behave like it, rising with backlighting, but, as Experiment 2 will show, do not transfer to another liquid.

Did the images contain a signal that would have supported constancy? Figure 7e plots, for every statistic, its *R*² with perceived milkiness against its *R*² with milk level (the five concentrations coded 1 to 5). The five levels were chosen to be perceptually equally spaced in the pilot experiment, so milk level is the scale expected of an observer with perfect constancy; Spearman rank correlations with milk level gave very similar values (across the 308 statistics, the squared Spearman correlation with milk level and the *R*² with milk level were correlated at *r* = 0.98). The observers’ group-mean scale shared 67% of its variance with milk level; 46 statistics were more constant than that, and 13 followed milk level almost regardless of lighting (*R*² ≥ 0.8; listed beside the panel). They were mostly lightness statistics of the liquid surface below the rim, which lighting direction barely affects, and of the darkest pixels of the liquid body; the surface lightness (Figure 7f), which shared 87% of its variance with milk level, is an example. Such constancy signals were available, but the judgments did not follow them: none of the 13 explained more than 62% of the variance of the observers’ scales, against 74% for the body lightness and 82% for the best statistic, and the statistics that fitted the judgments best were all affected by lighting.

If observers differ in constancy because they differ in how much they rely on the body or surface lightness, a model that weights the two should capture the individual variation. We therefore fitted each observer’s scale with a weighted sum of the body lightness and the surface lightness, as representatives of a lighting-dependent and a lighting-independent signal (weights constrained to be positive). This raised the median *R*² from 0.73 for the body alone to 0.87, and observers with a larger lighting effect gave more weight to the body (Figure 7g, one point per observer; *r* = 0.88, *p* < 0.001).

Chromatic and achromatic statistics (179 and 129 of the 308) were similarly predictive in Experiment 1: the best single statistic of each kind reached *R*² = 0.82, and neither the best single statistic nor the best pair of each kind differed reliably across observers (signed-rank tests, *p* = 0.09 and 0.08).

## 4. Experiment 2: milk in coffee

### 4.1 Perceptual scales

Adding milk to coffee changes its color as well as its lightness. Experiment 2 asked whether this extra chromatic signal improves constancy, and whether the account of Experiment 1 transfers to another liquid. Milk was added to a weak coffee solution (1 g of instant coffee in about 850 ml of water, much weaker than coffee as it is usually drunk, so the stimuli do not look like a typical cup of coffee) in volumes and at lighting directions largely matched to Experiment 1 (Figure 8).

**Figure 8.**
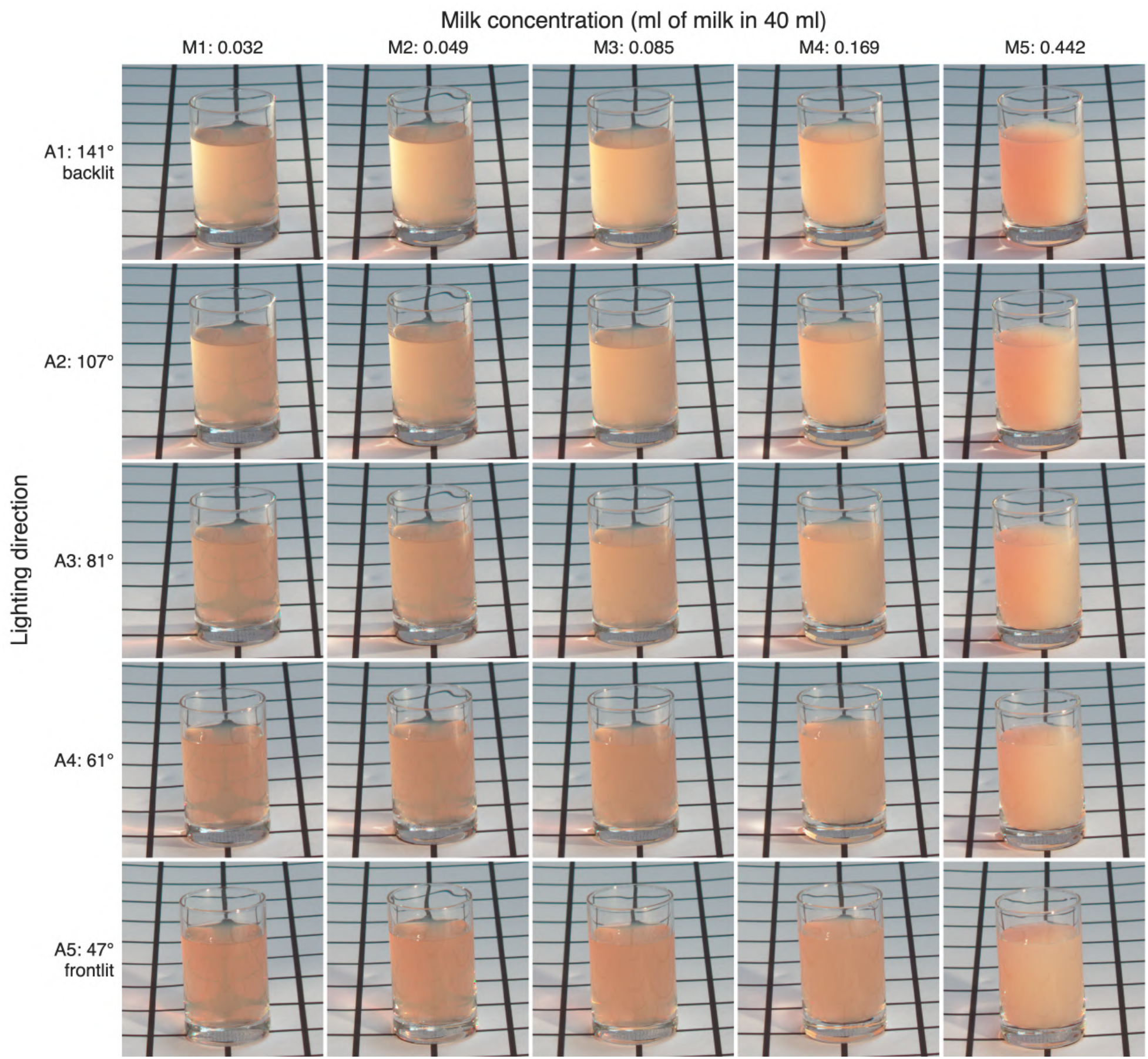
The 25 stimuli of Experiment 2 (milk in coffee), arranged as in Figure 2 (M1 to M5: 0.032, 0.049, 0.085, 0.169 and 0.442 ml of milk in a total liquid volume of 40 ml; A1 to A5: θ = 141.3°, 106.5°, 80.6°, 61.4° and 46.9°).

The result replicated Experiment 1 (Figure 9). Concentration, lighting and their interaction were again significant (*F*(4, 60) = 182.7, *F*(4, 60) = 129.8 and *F*(16, 240) = 9.98, all *p* < 0.001); the lighting effect was 0.35 of the response range (95% CI 0.29 to 0.41; *t*(15) = 11.6, *p* < 0.001) and decreased from 0.46 for the most dilute to 0.22 for the most concentrated mixture (paired *t*(15) = 3.60, *p* = 0.003); and the most dilute backlit mixture again looked milkier than the frontlit mixture with more than twice as much milk (*t*(15) = 2.86, *p* = 0.012) and did not differ reliably from the one with five times as much (mean difference 0.04, 95% CI −0.03 to 0.11; *t*(15) = 1.14, *p* = 0.27). The group-mean scales of the two experiments were almost identical (*r* = 0.97 across the 25 conditions). We therefore found no evidence that the color change of coffee improved constancy: the lighting effect (the measure of inconstancy) was 0.35 against 0.33 in Experiment 1 (Welch’s *t* test between the two groups of observers, *t*(21.5) = 0.34, *p* = 0.74; 95% CI of the difference −0.09 to 0.12), and 0.34 against 0.30 within the nine observers who did both experiments (paired *t*(8) = 1.31, *p* = 0.23; 95% CI −0.03 to 0.12).

**Figure 9.**
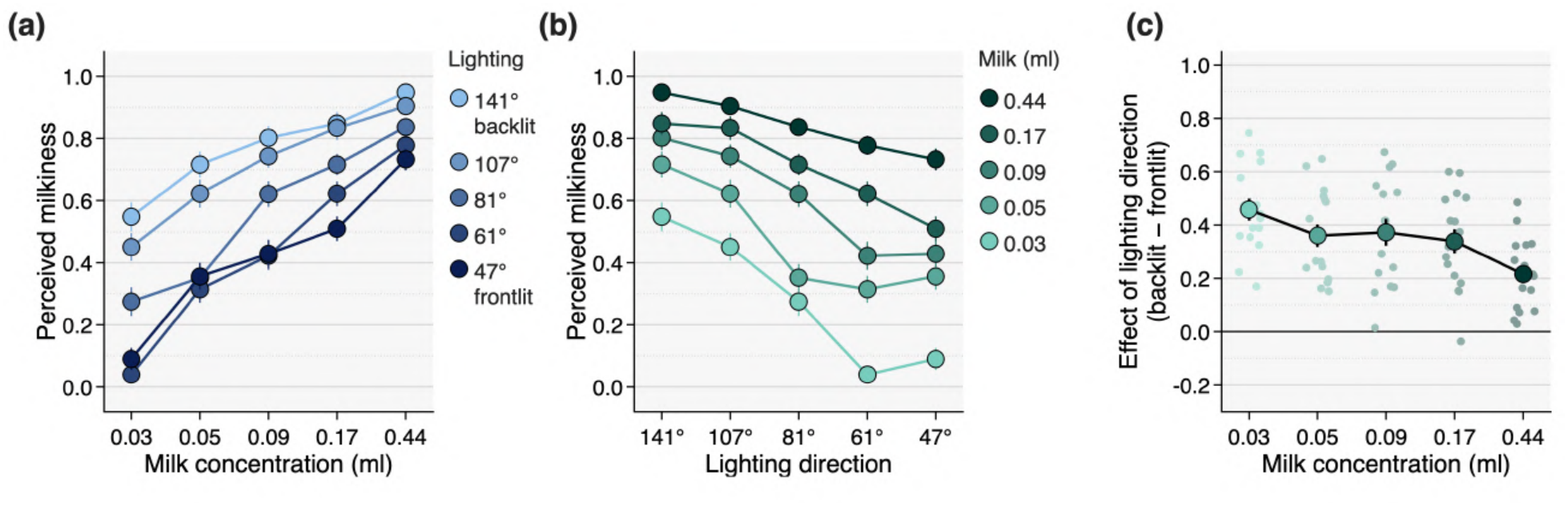
Group-mean perceptual scale of Experiment 2 (milk in coffee, *n* = 16), plotted as in Figure 4.

Observers again agreed closely (each observer’s scale correlated to the mean of the others with *R*² = 0.86) and spanned a similar range of lighting effects, from 0.13 (S2) to 0.53 (S19; Figure 10); the nine observers who did both experiments were consistent, those relatively constant with water being relatively constant with coffee (*r* = 0.76, *p* = 0.017). Under the additive model lighting had two thirds of the effect of milk (0.39 against 0.61 of the response range; paired *t*(15) = 4.28, *p* < 0.001; Figure 11), not reliably different from Experiment 1 (Welch *t*(25.0) = 1.33, *p* = 0.20), and the additive model was again rejected for every observer (likelihood-ratio tests, all *p* < 0.001).

**Figure 10.**
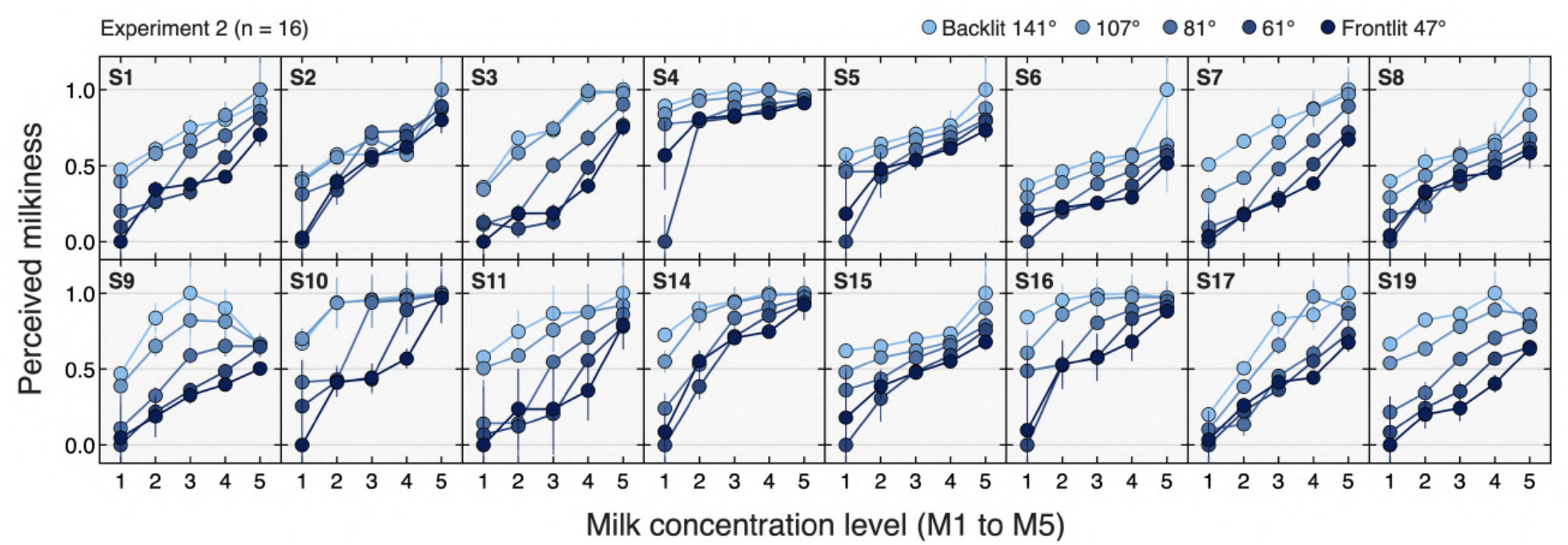
Perceptual scales of the 16 observers of Experiment 2, plotted as in Figure 5. Observers who took part in both experiments have the same label in both figures (S1, S2, S5, S8, S10, S11, S15, S16 and S19).

**Figure 11.**
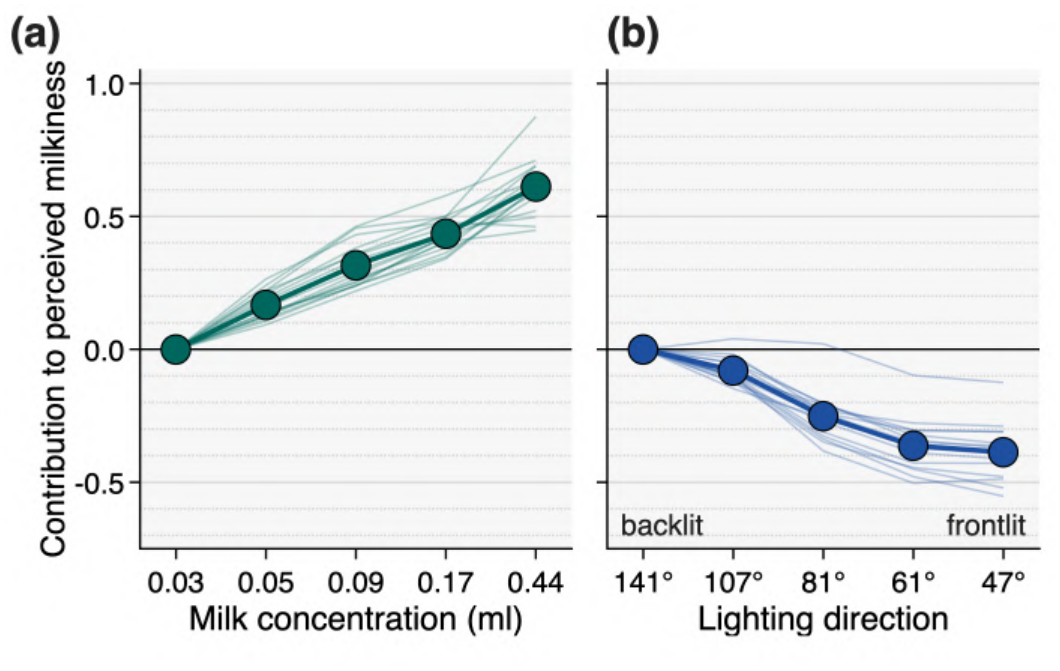
Additive conjoint model, Experiment 2, plotted as in Figure 6.

### 4.2 Image statistics

Figure 12 repeats the analysis of Figure 7 for the coffee mixtures. The chance level was *R*² = 0.38 and 70 statistics exceeded it (Figure 12a). The best of all 308 was again the mean lightness of the body of the liquid (*R*² = 0.75), and the fifteen best (Figure 12b) were lightness and b* (yellow–blue) statistics of the body and the glass, together with the horizontal gradient of saturation across them, from the lit to the shadowed side.

**Figure 12.**
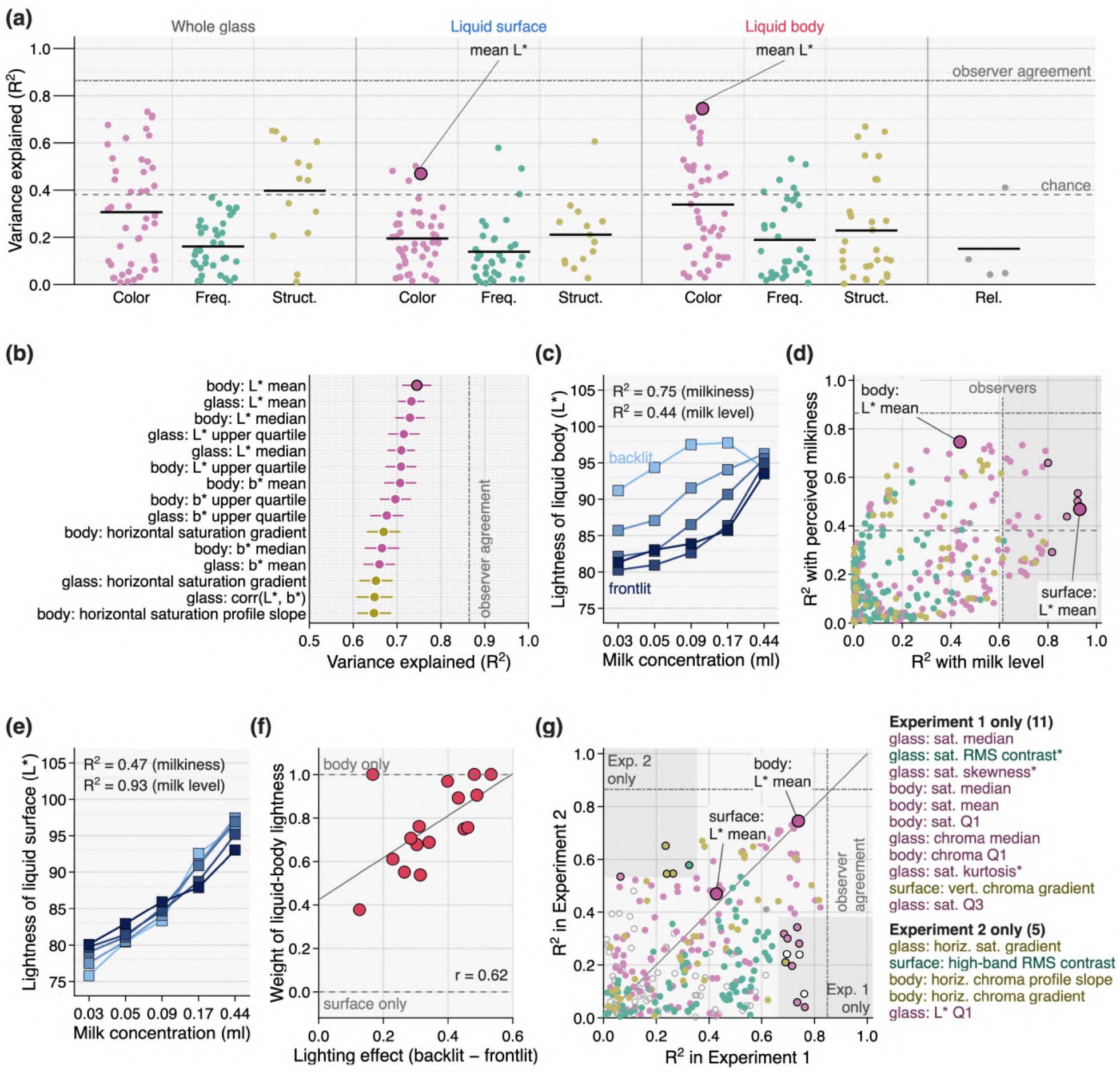
Image statistics and perceived milkiness, Experiment 2. (a) and (b) as Figure 7a and b (in (a) only the two lightness signals are named); (c) mean lightness of the liquid body against milk concentration, as Figure 7c (colors from light to dark blue denote the lighting direction, from backlit, A1, to frontlit, A5); (d) constancy signals, as Figure 7e; (e) mean lightness of the liquid surface, with the line colors of (c); (f) as Figure 7g. (g) Variance explained by each statistic in Experiment 2 against that in Experiment 1, colored by family; open symbols are statistics whose correlation with perceived milkiness changed sign between experiments; dash-dotted lines mark the agreement between observers; the two lightness signals are named. The shaded regions hold the statistics specific to one experiment (among the thirty best in one experiment and below chance in the other), which are outlined and listed beside the panel (sat., saturation; Q1 and Q3, quartiles; P99, 99th percentile; horiz. and vert., horizontal and vertical gradients; an asterisk marks a correlation that reversed sign).

The body lightness again explained 75% of the variance of the observers’ scales (Figure 12c). Constancy signals were again present, but the judgments did not follow them (Figure 12d): 36 statistics followed milk level more closely than the observers’ scale did (*R*² = 0.61), seven of them almost regardless of lighting (*R*² ≥ 0.8), all lightness or b* statistics of the liquid surface and the glass, and none of the seven explained more than 66% of the variance of the judgments. The surface lightness (Figure 12e) shared 93% of its variance with milk level but explained 47% of the judgments (signed-rank *W* = 132, *p* < 0.001, against the body lightness). The weighted sum of the two signals fitted in Experiment 1 explained 88% of the group-mean scale of Experiment 2 unchanged, and observers with a larger lighting effect again gave more weight to the body (Figure 12f, one point per observer; *r* = 0.62, *p* = 0.011). Not every statistic transferred from water to coffee, however (Figure 12g, which plots the *R*² of each statistic in Experiment 2 against its *R*² in Experiment 1): eleven of the thirty best statistics of Experiment 1 fell below chance in Experiment 2, every one of them a saturation or chroma statistic, because in water milk raises saturation whereas in coffee it dilutes a colored liquid. Statistics specific to coffee were few and weak (five of its thirty best had been below chance in water; none reached *R*² = 0.7).

In coffee, color pulled ahead. The mean b* of the body (*R*² = 0.71) was close behind the best statistic, and the best pair of chromatic statistics, fitted to each observer’s scale under cross-validation, beat the best pair of achromatic statistics in 15 of 16 observers (median *R*² 0.86 against 0.78; signed-rank *W* = 121, *p* = 0.006); the best single statistics of the two kinds (chromatic versus achromatic) did not differ reliably (*p* = 0.44).

## 5. Integrated analysis of Experiments 1 and 2

### 5.1 Individual observers

Figure 13 shows, for every observer, the *R*² of all 308 statistics with that observer’s scale, with the best statistic named, together with the reliability of that scale: the correlation between the scales fitted to two halves of the observer’s sessions, corrected to the full length of the data (Spearman–Brown), which is the most any statistic can be expected to explain. The group-level account of sections 3.4 and 4.2 describes what observers have in common. Individually, no single statistic was best for everyone. In Experiment 1 the best statistic was a saturation statistic of the glass or the body for nine of the 12 observers. In Experiment 2 it was a lightness or b* statistic of the body or the glass for ten of the 16. The body lightness came within 0.05 of the best *R*² for only four observers in Experiment 1 and eight in Experiment 2. The two observers least affected by lighting in coffee, S4 and S5, were best described by statistics of the liquid surface.

**Figure 13.**
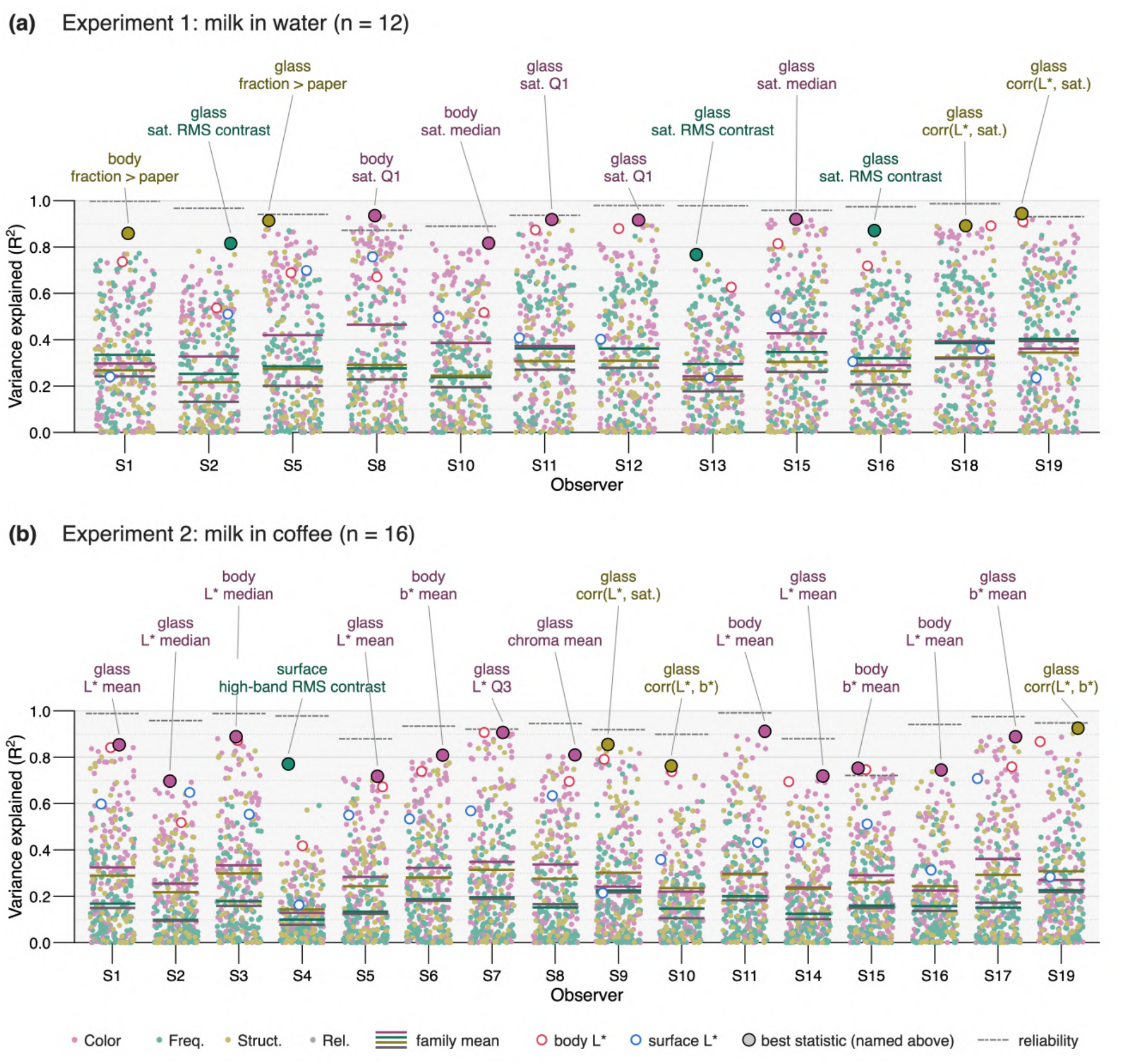
The best image statistic of each observer. (a) Experiment 1, (b) Experiment 2. Each column is one observer, labeled as in Figures 5 and 10; the dots are the *R*² of each of the 308 statistics with that observer’s scale, colored by family, and the short lines in the same colors the mean of each family. The large symbol is the best statistic, named above the column (sat., saturation; Q1 and Q3, quartiles; fraction > paper, fraction of pixels brighter than the paper); the open red and blue symbols are the mean lightness of the liquid body and surface respectively; the dash-dotted line is the reliability of the observer’s scale (the correlation between the scales fitted to two halves of the sessions, corrected to the full length of the data), the most a statistic can be expected to explain for that observer.

### 5.2 Cue integration model

The analyses so far ranked single statistics. Observers may combine several, and a weighted combination of statistics with different patterns over the stimuli could also capture individual differences in the shape of the scales. With 308 statistics and 25 stimuli per experiment, however, any combination chosen after seeing the data fits that data by construction. We therefore asked how well one linear model predicts perceived milkiness in both liquids at once, under cross-validation. The 50 stimuli of the two experiments were pooled; each was described by the 308 statistics, standardized within its experiment, and by the group-mean scale of its experiment, and a model with one set of weights for both was fitted. Statistics were chosen by forward selection, adding at each step the one that most improved the fit, up to six. As a data-driven alternative that uses every statistic, we fitted ridge regression using the first eleven principal components of the 308 statistics (the leading components, which together carry 90% of the variance of the statistics across the 50 stimuli), with the penalty chosen by cross-validation. Every model was evaluated by nested cross-validation. Each combination of milk concentration and lighting direction occurs once in each experiment, and the two stimuli of such a condition show the same glass with a matched amount of milk under matched lighting and received similar judgments (*r* = 0.97 between the group-mean scales of the two experiments; Section 4.1), so that a model tested on one of them after being fitted to the other would in effect have seen the test stimulus. Both stimuli of a condition were therefore held out together: the choice of statistics (or of components and penalty) and the weights were determined from the other 48 stimuli, with the same grouping wherever a choice was made within them, and the two held-out stimuli were predicted, in turn for each of the 25 conditions. The cross-validated *R*² (1 − SSE/SST over the 50 predictions) thus rewards neither the selection nor the similarity of the two experiments. The same models were fitted to the scales of the nine observers who took part in both experiments.

Figure 14a shows the result for the group-mean scales. The lightness of the liquid body alone, the statistic that forward selection chose first, predicted 82% of the within-liquid variance of the group-mean scales of both experiments. Additional statistics did not help until the fifth (the statistics chosen differed between folds, and *R*² fell to 0.75 with three); five reached 0.86 and six 0.91 (Figure 14c). The six chosen on all 50 stimuli (Figure 14b) added to the body lightness the skewness of the saturation of the body, the first percentile of the chroma and the lower quartile of the lightness of the whole glass, and two spectral measures of the body, that is, chromatic and achromatic statistics alike. Ridge regression on the 11 leading components reached 0.92 (Figure 14d). For individual observers (not shown) the gain was larger: the body lightness alone predicted a median of 67% of the variance of an observer’s 50 scale values, six statistics 79% and ridge regression 87%, more than the agreement between these observers (0.77), and both models beat the body lightness in all nine observers (signed-rank *W* = 45, *p* = 0.004 for each). A linear model of a few statistics, with the same weights for both liquids, thus predicts the judgments better than any single statistic, and what it adds to body lightness is largely variance specific to individual observers.

**Figure 14.**
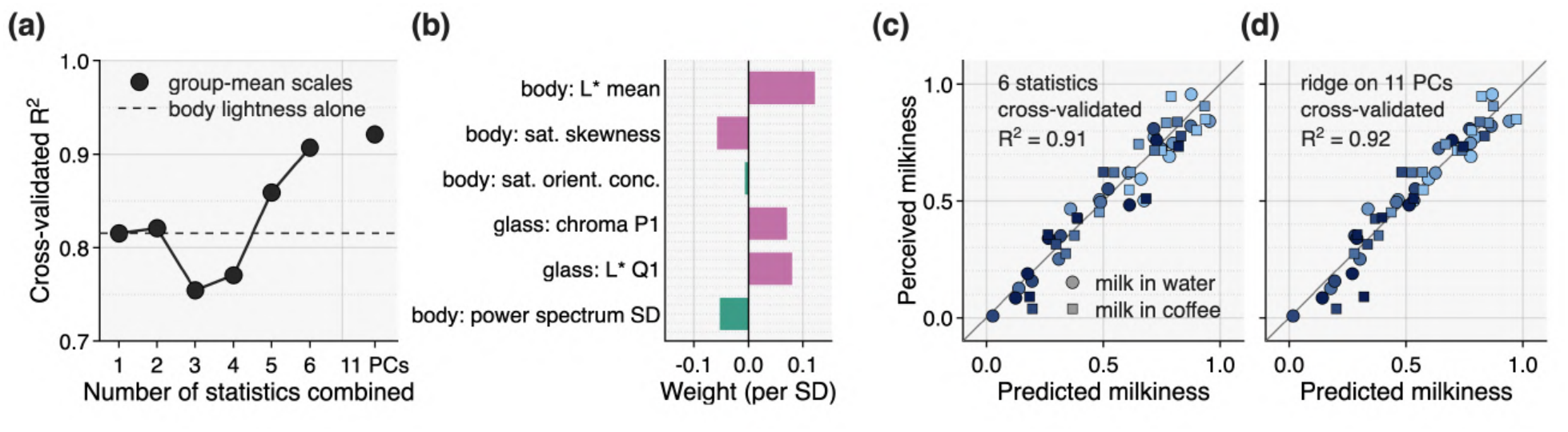
One model of perceived milkiness for both liquids. (a) Cross-validated *R*² of the group-mean scales over the 50 stimuli of the two experiments against the number of statistics combined (forward selection), and for ridge regression on the principal components of all 308 statistics (’11 PCs’, the leading components that carry 90% of the variance of the statistics). Every model has one set of weights for both liquids and is evaluated by nested cross-validation in which the two stimuli of a condition (the same milk concentration and lighting direction in the two experiments) are held out together. Dashed line, the body lightness alone. (b) The six statistics chosen on the group-mean scales, in order of entry from the top (sat., saturation; orient. conc., orientation concentration of the saturation image; P1, 1st percentile; Q1, lower quartile), with their weights per standard deviation of the statistic; colors as in Figure 7. (c) Group-mean perceived milkiness of the 50 stimuli against the cross-validated prediction of the six-statistic model; circles, milk in water; squares, milk in coffee. (d) As (c), for ridge regression on the 11 principal components. Colors from light to dark blue denote the lighting direction, from backlit (A1) to frontlit (A5).

## 6. General discussion

Observers were asked to judge the relative milkiness of liquids, and their answers depended not only on the amount of milk in the mixture, but also on the direction of the lighting. Most observers were sensitive to the composition of the liquid, since perceived milkiness rose in an orderly way with concentration at every lighting direction, but they did not separate it from the influence of the lighting conditions. Moving the light from the front of the glass to the back changed the apparent amount of milk by about as much as a fivefold change in its actual concentration. The effect of lighting direction remained highly similar for milk–water mixtures and for milk–water–coffee mixtures: coffee changed the color of every stimulus, but the perceptual scales of the two experiments were almost identical. The lighting effect exceeded a quarter of the response range in 22 of the 28 individual perceptual scales.

This limitation of constancy was not imposed by the images. A photograph on a display is an impoverished stimulus, and one might suppose that separating the liquid from the lighting demands an elaborate computation, in which the direction of the light is first estimated from the scene, for example from the direction of the cast shadows, and is then discounted. Instead, our analysis shows that simple statistics computed within the object itself followed milk concentration almost regardless of lighting direction, the clearest example being the mean lightness of the liquid surface, visible below the rim of the glass. In these images, constancy was therefore less a matter of how to compute than of where to look: the same simple quantity, mean lightness, was strongly affected by lighting direction in one region of the glass and almost unaffected in a neighboring region.

Why did the human judgments not follow this information? We can only speculate, but three considerations seem relevant. The first is that judging milk by the lightness of the body of the liquid, as observers appear to have done, may be a sound strategy in everyday life. Our most concentrated mixture contained about 1% milk, presumably far less than is usually added to tea or coffee. In drinks as they are usually prepared, a lighter drink is a milkier drink wherever the light is. Observers may therefore have applied a well-founded habit to a range of concentrations in which it no longer holds.

The second consideration is salience. The body of the liquid is the largest region of the glass, whereas the surface is a narrow band below the rim. Moreover, when backlit, the body region is also the lightest: in the three most dilute mixtures of both liquids the backlit body was about 14 to 18 L* units lighter than the surface, whereas the two were about equally light under frontal lighting. This may parallel biases shown in lightness judgments: observers who judge the lightness of an object tend to sample its brightest parts (Toscani et al., 2013).

The third consideration is that a static photograph removes the conditions under which liquids are normally judged. In real-world conditions, a liquid is poured and stirred and swirls in the glass, and both the glass and the head can move. The properties of liquids can be derived from observing their motion (Paulun et al., 2015; van Assen & Fleming, 2016; van Assen et al., 2018). We also know that motion and binocular cues contribute to perceived translucency (Tamura et al., 2018; Gigilashvili et al., 2023), and that observers who can handle an object explore it actively and purposefully (Ferwerda & Padhye, 2021; Lin et al., 2025). Turning a glass against the light reveals how its appearance depends on lighting direction (Nomachi et al., 2026; Morimoto, Nomachi, & Tamura, 2026), and this dependence is itself informative: for our images, a dilute mixture would change greatly with lighting direction, whereas a concentrated one would change little.

Nevertheless, it is notable that, faced with static images, observers did not appear to apply an internalized correction for lighting direction. Color constancy offers an interesting contrast (Smithson, 2005; Brainard & Maloney, 2011; Foster, 2011). A change in the spectrum of the illumination is corrected in part by early mechanisms such as chromatic adaptation, which rescales the cone signals. Proposals for setting the scaling include using the global mean or the brightest elements of the scene. Although the structure of our MLCM data suggests that, at least to first order, a multiplicative correction of the apparent milk concentration would equate perceived milkiness across lighting directions, it may be that a simple image-based measure for setting the scale factor is not available. In other words, a change in the direction of the illumination has no such image-based signature, and the visual system may lack a comparably simple way to discount it. Taken together, these considerations suggest that translucency constancy may improve when observers can change the lighting or viewpoint interactively, when the liquid is in motion, or perhaps with feedback, given that the weight assigned to a cue depends on its reliability (Landy et al., 1995; Ernst & Banks, 2002).

What, then, did the judgments follow? Our answer may to some extent depend on which image statistics are considered. When experimenters select a few candidate statistics in advance, the conclusions are necessarily limited to those candidates. In this study, we therefore sought to minimize the influence of our own expectations on the selection of candidate statistics, and systematically computed the same families of statistics across all regions of the glass.

Our approach remains correlational, however, and a statistic that closely predicts perceptual judgments is not necessarily one that observers actually compute (Anderson & Kim, 2009; Marlow et al., 2012). Experiment 2 helps to mitigate this limitation by introducing coffee as a manipulation of the image statistics. Adding coffee altered the relationship between many statistics and milk concentration, even reversing it for some, while perceptual judgments remained almost unchanged. A statistic that underlies observers’ judgments should retain its predictive power across this manipulation. Many statistics failed this test, and those that survived were simple ones. In both liquids the judgments followed low-level statistics of the lightness of the liquid, and they are well summarized by a weighted sum of two signals: the lightness of the body, which lighting direction affects, and the lightness of the surface, which it largely does not. This description is a simplification, since models that combined more statistics predicted individual observers better (Section 5.2), but nothing in either experiment contradicts it qualitatively.

Interpreting data from individual observers calls for the same caution. For each observer there was some single statistic that correlated highly with the perceptual scale (Figure 13), and it is tempting to read this as revealing that observer’s personal strategy. However, we do not propose this view. The best of 308 correlated candidates, fitted to 25 data points, fits well partly by chance, and the proper test is whether it holds in new data. For the nine observers who did both experiments, it did not hold reliably. The statistic that best described data from an observer viewing milk–water mixtures explained a median of only 18% of the variance of the same observer’s judgments of milk–water–coffee mixtures (81% in the opposite direction), whereas the two lightness signals, with the weights fitted in one experiment, explained 80% and 86% of the variance in the other. Whether a description holds across both experiments is thus the important validation, and by this criterion two simple signals are more robust than any statistic selected for a single observer.

Our conclusions concern judgments from static images of one glass, from one viewpoint, with a single light source moved in one plane. Within these limits they have a practical implication, because much of our experience of translucent materials can come through images: photographs of food, drinks and cosmetics in online retail, paintings, and computer-generated imagery. In such images, the apparent composition of a material can be shifted systematically through image statistics that the lighting controls, even when the image is reproduced at high dynamic range. A photographer who lights a drink from behind manipulates the statistics that predicted the judgments of our observers. The converse is also true: depending on the lighting under which an item was photographed or rendered, a viewer can easily misjudge how translucent it is, or what it is made of. Whether real liquids that can be moved and handled are judged with the same limited constancy remains an open question.

## 7. Conclusion

Visual judgments of the milkiness of a liquid depend strongly on where the light comes from. For the dilute mixtures that we tested, the effect is comparable to a fivefold difference in the volume of milk; it is largest for the most dilute mixtures, and is similar for milk in water and milk in coffee. The judgments are captured by simple image statistics that are affected by lighting, although the statistic that fits best differs between observers. Statistics that would have supported constancy were present in the images but the judgments did not follow them. A linear model of a few statistics, with the same weights for both liquids, predicts the judgments of both. Judgments of the composition of a translucent liquid thus show limited constancy across lighting direction, and are instead highly influenced by simple image statistics of local regions of the image containing views of the liquid.

## Acknowledgments

For the purpose of open access, the author has applied a CC BY public copyright license to any Author Accepted Manuscript version arising from this submission.

## Appendix: the image statistics

**Figure A1.**
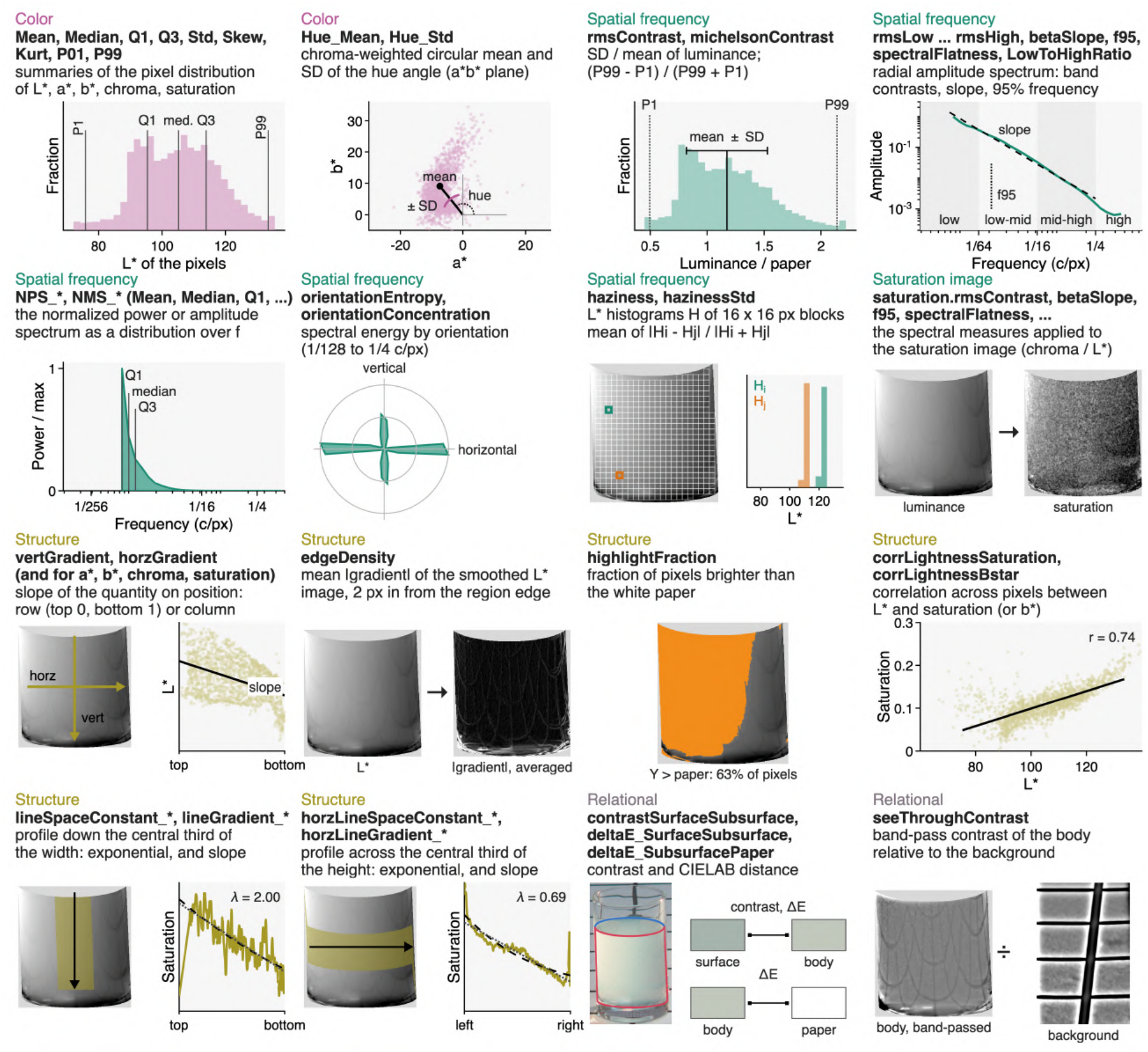
How the image statistics are computed, illustrated on the liquid body of one stimulus (M3A2 of Experiment 1; the same operations are applied to the whole glass and the liquid surface). Color: the distribution of a color coordinate over the pixels of the region (here L*), summarized by its mean, median, quartiles, 1st and 99th percentiles, standard deviation, skewness and kurtosis, after clipping to the 0.5th to 99.5th percentiles; the hue angle in the a*b* plane, as a chroma-weighted circular mean and standard deviation. Spatial frequency: RMS and Michelson contrast of the luminance image; its radial amplitude spectrum, with the four bands of the RMS contrast measures, the slope fitted between 1/128 and 1/4 cycles per pixel (c/px) and the frequency below which 95% of the energy lies; the normalized spectrum treated as a distribution over frequency, summarized by its moments; the energy over orientation; the haziness contrast between the lightness histograms of 16 × 16 pixel blocks; and the same spectral measures applied to the saturation image. Structure: the vertical and horizontal gradients, as the slope of a regression of the quantity on pixel position; edge density, the mean gradient magnitude of the smoothed L* image over the pixels more than 2 px inside the region, so that the outline of the region does not count as an edge; the fraction of pixels brighter than the paper; the correlation across pixels between L* and saturation or b*; and, for the body only, the profile of a quantity down a vertical line (mean over the central third of the width, upper 85% of the depth) and across a horizontal line (central third of the height, full width), each summarized by the space constant of a fitted exponential and by a linear slope. Relational: the luminance contrast and the CIELAB distance between the mean colors of the surface and the body, the distance between the body and the paper, and the band-pass (1/64 to 1/4 c/px) contrast of the body relative to the background.

Table A1 lists the 308 image statistics, by family, with their names in the data files of the repository, their definitions and what they capture. All were computed from the CIE XYZ image of each stimulus after a 3 × 3 median filter had removed single-pixel noise. Color is CIELAB relative to the white paper of the same image (the median X, Y and Z of the pixels that lie more than 15 pixels outside the outline of the glass and whose luminance is at or above the median of that region, which leaves out the grid lines and shadows), so that L* = 100 is the paper and a backlit liquid can exceed it; chroma is C*ab = (a*² + b*²)½ and saturation is chroma divided by lightness; luminance is Y relative to the paper; spatial frequency is in cycles per pixel (c/px) of the 923 × 896 pixel stimulus image. Within a region, values were clipped to their 0.5th–99.5th percentile range before moments, correlations and spectra were computed, so that small specular highlights do not dominate. Except where a region is named, each statistic was computed in each of the three regions of interest (whole glass, liquid surface, liquid body), giving 3 × 96 = 288 statistics, plus 16 for the liquid body alone and 4 that compare regions.

**Table A1.** The image statistics.

| **Statistic (name in the data files)** | **Definition** | **What it captures** |
|---|---|---|
| **Color statistics (family chromatic, 47 per region)** |  |  |
| <quantity>_Mean, _Median, _Q1, _Q3, _Std, _Skew, _Kurt, _P01, _P99 | Mean, median, lower and upper quartile, standard deviation, skewness, kurtosis, and 1st and 99th percentile of the quantity over the pixels of the region. Computed for each of the five quantities below (45 statistics). | Where the distribution of the quantity sits (mean, median, percentiles), how spread out it is (SD, quartiles), and whether it has a tail of unusually bright or vivid pixels (skewness, kurtosis). |
| Lstar_* | CIELAB lightness L*, relative to the white paper of the same image (paper = 100). | How light the region is. The body of the liquid gets lighter as milk is added and as the light moves behind the glass. |
| Astar_* | CIELAB a*, the red–green coordinate. | Red–green tint of the liquid. |
| Bstar_* | CIELAB b*, the yellow–blue coordinate. | Yellow–blue tint; in coffee it changes as milk is added. |
| **Statistic (name in the data files)** | **Definition** | **What it captures** |
| Chroma_* | CIELAB chroma, C*ab = (a*<sup>2</sup> + b*<sup>2</sup>)½. | How colorful the region is, whatever its hue. |
| Saturation_* | Chroma divided by lightness, C*ab / L*. | Colorfulness relative to lightness. A glowing backlit liquid is bright and desaturated, so saturation falls with backlighting as well as with milk. |
| Hue_Mean, Hue_Std | Chroma-weighted circular mean and circular standard deviation of the hue angle atan2(b*, a*), in degrees. | The dominant hue of the region and how uniform it is. |
| **Spatial-frequency statistics (family frequency, 28 per region on the luminance image relative to the paper; the 7 marked † also on the saturation image, family saturation, 35 in all)** |  |  |
| rmsContrast † | Standard deviation of luminance divided by its mean. | Overall contrast of the region; on the saturation image, whether colorfulness is uniform or patchy. |
| michelsonContrast | (P99 − P1) / (P99 + P1) of luminance, from the 1st and 99th percentiles. | The range of luminance in the region. |
| rmsLow, rmsLowToMid, rmsMidToHigh, rmsHigh | RMS contrast in four bands of the amplitude spectrum: below 1/64, 1/64–1/16, 1/16–1/4 and above 1/4 c/px. | Contrast at coarse to fine scales: slow gradients and glow (low), the grid seen through the liquid and the edges of the glass (middle), fine texture and noise (high). |
| LowToHighRatio † | Energy below 1/16 c/px divided by the energy above it. | Blur: a scattering medium shifts energy from fine to coarse scales. |
| betaSlope † | Slope of the amplitude spectrum in log–log coordinates between 1/128 and 1/4 c/px. | How fast fine detail falls off; a steeper slope means a blurrier, smoother region. |
| spectralFlatness † | Geometric mean of the power spectrum divided by its arithmetic mean. | Whether the region is noise-like (flat spectrum) or dominated by a few scales. |
| f95 † | The spatial frequency below which 95% of the spectral energy lies. | The finest scale that carries appreciable energy. |
| orientationEntropy †, orientationConcentration † | Entropy and circular concentration of spectral energy over orientation. | Whether structure is isotropic or dominated by one orientation, such as the vertical walls of the glass or the lines of the grid. |
| NPS_Mean, _Median, _Q1, _Q3, _Std, _Skew, _Kurt; NMS_Mean, ... (14) | Moments of the radial power spectrum (NPS) and amplitude spectrum (NMS), each normalized to its maximum and treated as a distribution over spatial frequency. | The shape of the spectrum: where its energy is concentrated and how it tails off toward fine scales. |
| haziness, hazinessStd | Mean and standard deviation, over pairs of 16 × 16 pixel blocks, of ‖H_i − H_j‖<sub>1</sub> / ‖H_i + H_j‖<sub>1</sub> between the lightness histograms of the blocks (the haziness contrast of Vitor et al., 2023). | How much the distribution of lightness changes from place to place; a hazy medium flattens these local differences. |
| **Structure statistics (family structure, 14 per region, plus 16 for the liquid body)** |  |  |
| vertGradient, horzGradient | Slope of a linear regression of L* on the normalized row (top = 0, bottom = 1) and column (left = 0, right = 1) position of the pixels of the region, in L* units per region height or width. | Shading from the top to the bottom of the region and from the lit to the shadowed side. |
| vertGradient_Astar, _Bstar, _Chroma, _Saturation; horzGradient_Astar, ... (8) | The same regressions for a*, b*, chroma and saturation. | Gradients of color across the liquid. |
| edgeDensity | Mean magnitude of the gradient of the smoothed L* image, in L* per pixel, over the pixels more than 2 px inside the region (the gradient is then computed from pixels of the region only, and the outline of the region does not count as an edge). | How much sharp structure is visible: the grid behind the glass, the meniscus, highlights. |
| highlightFraction | Fraction of the pixels of the region whose luminance exceeds that of the paper. | Glow: how much of the region is brighter than the white reference, as a backlit liquid is. |
| corrLightnessSaturation, corrLightnessBstar | Pearson correlation, across the pixels of the region, between L* and saturation, and between L* and b*. | Whether the brighter parts of the liquid are also the duller (desaturated glow) or the yellower ones. |
| lineSpaceConstant_Saturation, _Lstar, _Bstar, _Chroma (liquid | The quantity is averaged over the central third of the body's width at each depth below its top edge, | How quickly color changes with depth below the surface, the saturation |
| **Statistic (name in the data files)** | **Definition** | **What it captures** |
| body only) | over the upper 85% of its depth, and the profile is fitted by c + a·exp(−d/λ); the statistic is λ, in units of the depth analyzed, searched between 0.05 and 2. | gradient of Chadwick et al. (2018); λ at its upper bound means a profile without curvature. |
| lineGradient_Saturation, _Lstar, _Bstar, _Chroma (liquid body only) | Linear slope of the same vertical profile, per unit depth. | The overall change of the quantity from the top to the bottom of the liquid body: a vertical gradient restricted to the center of the body (correlated 0.68 to 0.85 with the gradients over the whole body). |
| horzLineSpaceConstant_Saturation, _Lstar, _Bstar, _Chroma (liquid body only) | The same for a horizontal profile: the quantity is averaged over the central third of the body's height at each position from the left to the right side, over the full width, and the exponential is fitted from the left and from the right; the statistic is the λ of the better fit. | How quickly color changes from the side of the body toward its middle; the light came from one side, so the glow of a backlit liquid sits on one side and the directly lit part of a frontlit liquid on the other. |
| horzLineGradient_Saturation, _Lstar, _Bstar, _Chroma (liquid body only) | Linear slope of the horizontal profile, per unit width, from left to right. | The overall change of the quantity across the body, restricted to its central band of rows. |
| **Relational statistics (family relational, 4; comparisons between regions)** |  |  |
| contrastSurfaceSubsurface | (Y_s − Y_b) / (Y_s + Y_b), where Y_s and Y_b are the mean relative luminances of the liquid surface and the liquid body. | Whether the surface is brighter or darker than the body of the liquid. |
| deltaE_SurfaceSubsurface | Euclidean distance in CIELAB between the mean colors of the surface and of the body. | How different the surface and the body look in color. |
| deltaE_SubsurfacePaper | Euclidean distance in CIELAB between the mean color of the body and the paper (100, 0, 0). | How far the body of the liquid is from white; close to the lightness of the body for these stimuli. |
| seeThroughContrast | RMS contrast between 1/64 and 1/4 c/px within the liquid body, divided by the same quantity in the background. | Visibility of the grid through the liquid: how transparent the liquid is. |

